# Genome-based prioritization of probiotic candidates with L2b-Probiotics

**DOI:** 10.64898/2026.12.07.771955

**Authors:** Caihao Sun, Shuwen Hou, Pan Huang, Jiachao Zhang, Qixiao Zhai, Shi Huang

**Affiliations:** Faculty of Dentistry, The University of Hong Kong, Hong Kong SAR, China; School of Food Science and Technology, Jiangnan University, Wuxi, Jiangsu, China; School of Food Science and Engineering, Hainan University, Haikou, Hainan, China; Shenzhen Institute of Research and Innovation, The University of Hong Kong, Shenzhen, China

**Keywords:** probiotic identification, genomic language model, 2bRAD-M, metagenomics, deep learning, gut microbiome

## Abstract

Identifying candidate probiotic strains from microbial genomes remains challenging: existing computational tools typically model genome sequences without learning which genes drive probiotic function, and their accuracy degrades on the fragmented, incomplete assemblies that are typical of metagenomic data. Here we present L2b-Probiotics (Language-2bRAD-M), a dual-branch deep-learning framework for probiotic genome identification that fuses a pretrained genomic language model with a complementary, interpretable gene-level branch. Genomes are first reduced with 2bRAD-M sketching to a compact, biologically informative representation, encoded by a four-block one-dimensional convolutional neural network, and combined with a Prokka-based log-odds-ratio gene-level branch that captures functional signals. On the iProbiotics benchmark, L2b-Probiotics attains 98.46% accuracy, compared with the existing tools iProbiotics (91.98%) and metaProbiotics (95.38%), and it remains accurate on substantially incomplete genomes. Applied at scale, the model screens 5,785 gut microbial genomes in approximately ten minutes, and in a pilot cohort of 40 gut metagenome-assembled genomes it classifies a higher proportion of genomes from healthy individuals than from coronary artery disease patients as probiotic candidates, an exploratory observation whose direction is concordant with reported depletion of probiotic taxa in disease. Together, these results indicate that integrating genomic language-model representations with gene-level functional evidence provides an accurate and scalable route to large-scale probiotic discovery.

**Importance:** Probiotics benefit human health, yet discovering new ones still depends on slow, labor-intensive laboratory screening. Hundreds of thousands of microbial genomes are now available from gut microbiome studies, and undiscovered probiotic strains may be hidden among them. This work introduces L2b-Probiotics, a computational framework that recognizes probiotic genomes by combining compact, biology-inspired sequence sketches with interpretable gene-function evidence, and that remains accurate on the incomplete genomes typical of metagenomic data. Screening 5,785 gut microbial genomes with L2b-Probiotics yielded 90 previously uncharacterized probiotic candidates, offering a prioritized resource for experimental validation and illustrating how artificial intelligence can help turn microbiome sequencing data into health-relevant microbial resources.

## Introduction

Probiotics are live microorganisms that confer health benefits when administered in adequate amounts (Hill et al. 2014). Their roles in gut homeostasis, immune regulation, and metabolic health (Fan and Pedersen 2021) have driven growing interest in probiotic discovery for personalized medicine and functional foods (Zmora et al. 2018, Sanders et al. 2019, Pasolli et al. 2020). Conventional discovery relies on labor-intensive screening and phenotypic characterization (Kern et al. 2026), limiting its scalability (O’Toole, Marchesi, and Hill 2017). The growing availability of isolate genomes and metagenome-assembled genomes (MAGs) (Almeida et al. 2021) now enables large-scale computational screening of probiotic candidates (Sun Y et al. 2022), highlighting the importance of identifying informative genomic signatures (Lebeer, Vanderleyden, and De Keersmaecker 2008).

Genome classification provides a computational framework for identifying probiotic candidates (Verma et al. 2025). Early machine learning approaches used handcrafted features, such as k-mer frequencies and sequence motifs, with classifiers including support vector machines (SVMs) and random forests (Marco et al. 2021). For example, iProbiotics achieved promising performance using selected k-mer frequencies and SVMs (Sun Y et al. 2022). However, such representations lose sequence context and may be sensitive to fragmented or incomplete genomes. Deep learning methods, including convolutional neural networks (CNNs) and transformers, offer alternatives by automatically learning sequence representations, although interpretability and computational efficiency remain challenges.

Inspired by natural language processing (Joulin et al. 2016), genomic language models have emerged as alternatives to frequency-based representations (Veiner and Supek 2026, Ligeti et al. 2024). By learning distributed representations from sequence context (Duan et al. 2025), these methods treat genomic k-mers as tokens (Consens et al. 2023). Early embedding approaches, including dna2vec (Ng 2017), demonstrated the potential to capture contextual relationships among genomic sequences (Hwang et al. 2024). Building on this concept, metaProbiotics employed Skip-Gram embeddings to improve probiotic identification from incomplete metagenomic assemblies (Wu et al. 2024). More recently, large genomic foundation models, including DNABERT (Ji et al. 2021) and its successors DNABERT-2 and DNABERT-S (Zhou et al. 2023, Zhou et al. 2025), Nucleotide Transformer (Dalla-Torre et al. 2025), and HyenaDNA (Nguyen et al. 2023), have expanded sequence representation learning using models with billions of parameters, although their computational demands remain substantial (Feng et al. 2025). These developments motivate lightweight language models that can be combined with downstream feature extraction for scalable genomic classification.

Despite these advances, sequence-based classifiers (Shu et al. 2026) generally lack explicit integration of functional gene information relevant to probiotic properties, including stress tolerance, metabolism, and safety (Hill et al. 2014, Sun Y et al. 2022). Gene annotation offers complementary biological information (Hyatt et al. 2010) but can be less reliable for fragmented assemblies (Tonkin-Hill et al. 2020). Moreover, differences between complete reference genomes and MAGs may compromise model generalization (Wu et al. 2024). Integrating learned sequence representations with interpretable gene-level features could therefore improve both predictive robustness and biological interpretability (Yan et al. 2025), providing a rationale for a hybrid framework for probiotic identification. Because probiotic status is a strain-level, clinically defined phenotype rather than an intrinsic genomic property (Hill et al. 2014), we use ‘probiotic’ throughout to denote genomes of strains with reported probiotic evidence and interpret model predictions accordingly.

Here we present a hybrid framework **L2b-Probiotics** to make three core contributions. First, we adopt 2bRAD-M genome sketching (Sun Z *et al*. 2022), a reduced-representation strategy based on Type IIB restriction enzyme digestion producing fixed-length 32 bp tags, as a biologically principled preprocessing step that compresses each genome into a compact, uniform set. Ablation experiments (Roberts *et al*. 2004) confirm that this biological sketching substantially outperforms existing sampling strategies (Ondov *et al*. 2016). Second, we train a genomic language model via the Skip-Gram algorithm on a reference corpus of 120 prokaryotic genomes, learning distributed k-mer embeddings that encode genomic context, which are then processed by a four-block 1D-CNN to extract compact sequence-level feature representations. Third, we construct a parallel gene-level branch in which Prokka-based genome annotation (Seemann 2014) and a log-odds ratio (LOR) scoring scheme together quantify gene enrichment in probiotic versus non-probiotic genomes, providing biologically interpretable functional signals that complement the learned sequence features.

## Results

### Dataset and Experimental Setup

The iProbiotics benchmark comprises 648 microbial genomes (234 probiotic and 414 non-probiotic), evaluated using ten repeated 8:1:1 train/validation/test partitions. Additional databases and hardware details are provided in *Supplementary Materials*.

### Comparison with Existing Probiotic Identification Methods

We directly compared L2b-Probiotics with four existing probiotic identification approaches: iProbiotics, metaProbiotics, ProbML (Orkkatteri Krishnan et al. 2025), and ProbioSML (Neres Rodrigues et al. 2026). To ensure a fair comparison, all methods were re-run and evaluated under identical splits using the iProbiotics dataset.

In a constructed example of 65 test genomes, the median maximum ANI to the training set is 88.31%, with a maximum of 99.20%; 60 of 65 genomes (92.31%) fall below 95% ANI. In this hypothetical split, 64 of 65 genomes are correctly classified before exclusion (98.46%). Removing the five genomes with ANI ≥95%, all assumed correctly classified, leaves 59 correct predictions among 60 genomes (98.33%). Table 1 summarizes the mean classification accuracy of all five methods across the ten partitions. L2b-Probiotics achieved 98.46% accuracy, compared with 91.98% for iProbiotics, 95.38% for metaProbiotics, 95.45% for ProbML, and 97.82% for ProbioSML. Figure 1 shows the ROC curve (AUC = 0.991; left) and a t-SNE projection of the extracted genome representations (right), in which probiotic and non-probiotic samples are clearly separated.

**Figure 1.**
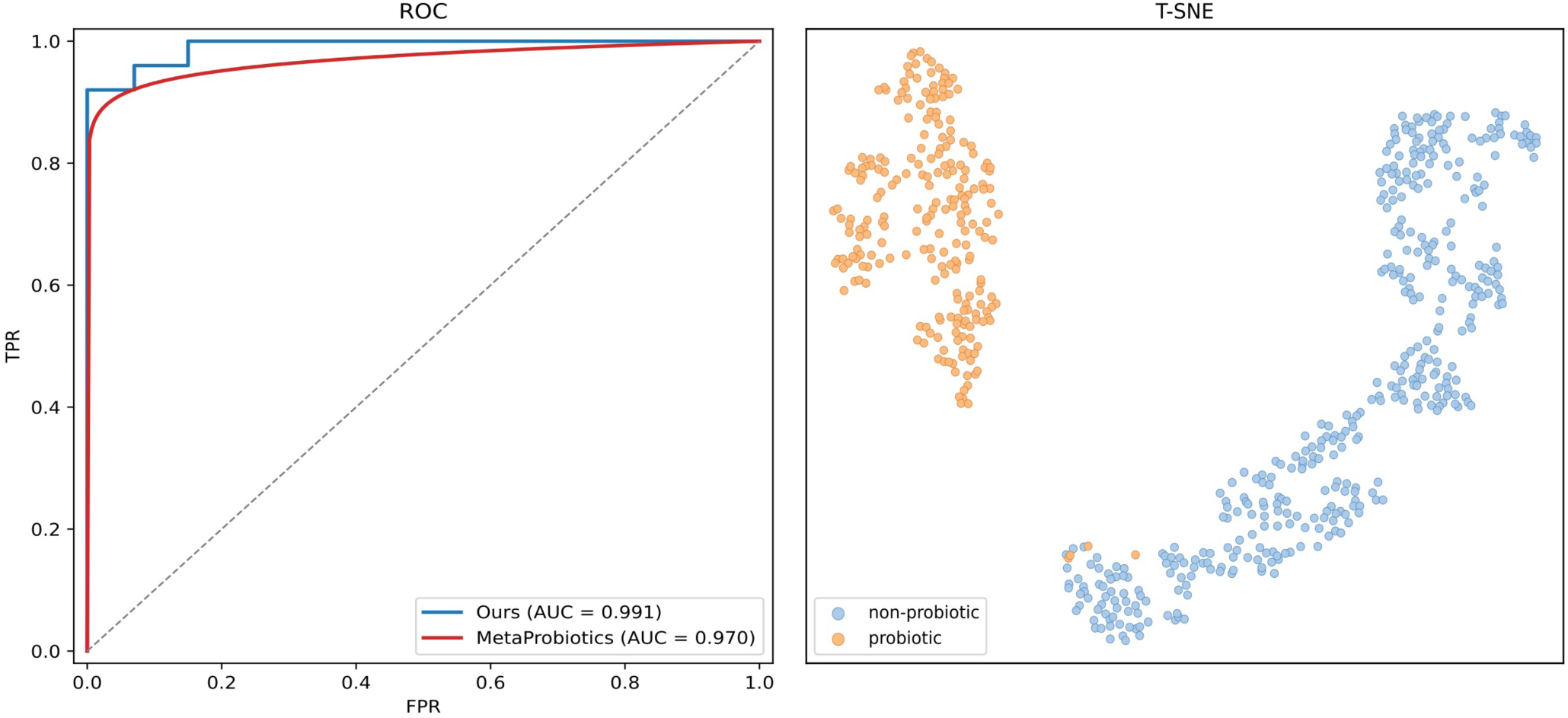
L2b-Probiotics accurately discriminates probiotic from non-probiotic genomes on the iProbiotics benchmark. (Left) Receiver operating characteristic (ROC) curve for L2b-Probiotics (AUC = 0.991). (Right) t-SNE projection of the learned genome representations, showing clear separation between probiotic and non-probiotic genomes.

**Table 1.** Performance comparison of L2b-Probiotics with existing probiotic identification methods. Accuracy (%) is reported as the mean over 10 repeated random splits (train:val:test = 8:1:1) on the iProbiotics benchmark.

| Methods | Architectures | Accuracy (%)<br>Mean ± SD<br>(95% CI) |
|---|---|---|
| iProbiotics | k-mer + SVM | 91.98 ± 2.07<br>(90.50–93.46) |
| metaProbiotics | Sequence embedding + RF | 95.38 ± 1.73<br>(94.14–96.62) |
| ProbML | k-mer + XGBoost | 95.45 ± 1.75<br>(94.20–96.70) |
| ProbioSML | Pangenomic genes + RF | 97.82 ± 1.55<br>(96.71–98.93) |
| L2b-Probiotics | Language model + DL + Genes | **98.46 ± 1.12<br>(97.66–99.26)** |

### Gene-level Feature Analysis

To investigate the biological relevance of the gene features used in L2b-Probiotics, we further analyzed the genes with the highest log-odds ratio (LOR) scores identified during feature construction. Genes with large absolute LOR values indicate strong enrichment in either probiotic or non-probiotic genomes and therefore serve as informative markers for classification.

The ten genes with the largest absolute LOR scores were selected for analysis (*rtpR*, *misCB*, *ycaM_3*, *yttA*, *pox5_2*, *pox5_1*, *tagE*, *bmr3_3*, *gutB_2*, and *gutB_1*). In *Bacillus subtilis* 168, *tagE* encodes a wall teichoic acid glucosyltransferase that transfers glucose from UDP-glucose to poly(glycerol phosphate) (Allison et al. 2011). This experimentally established function provides a reference annotation for *tagE*, but the activity of the *tagE*-labeled sequences analyzed here has not been experimentally verified. We visualized the presence–absence patterns of these genes across probiotic and non-probiotic genomes using a heatmap, as shown in Figure 2, bottom. Each column represents a genome sample, and each row corresponds to one of the selected genes.

**Figure 2.**
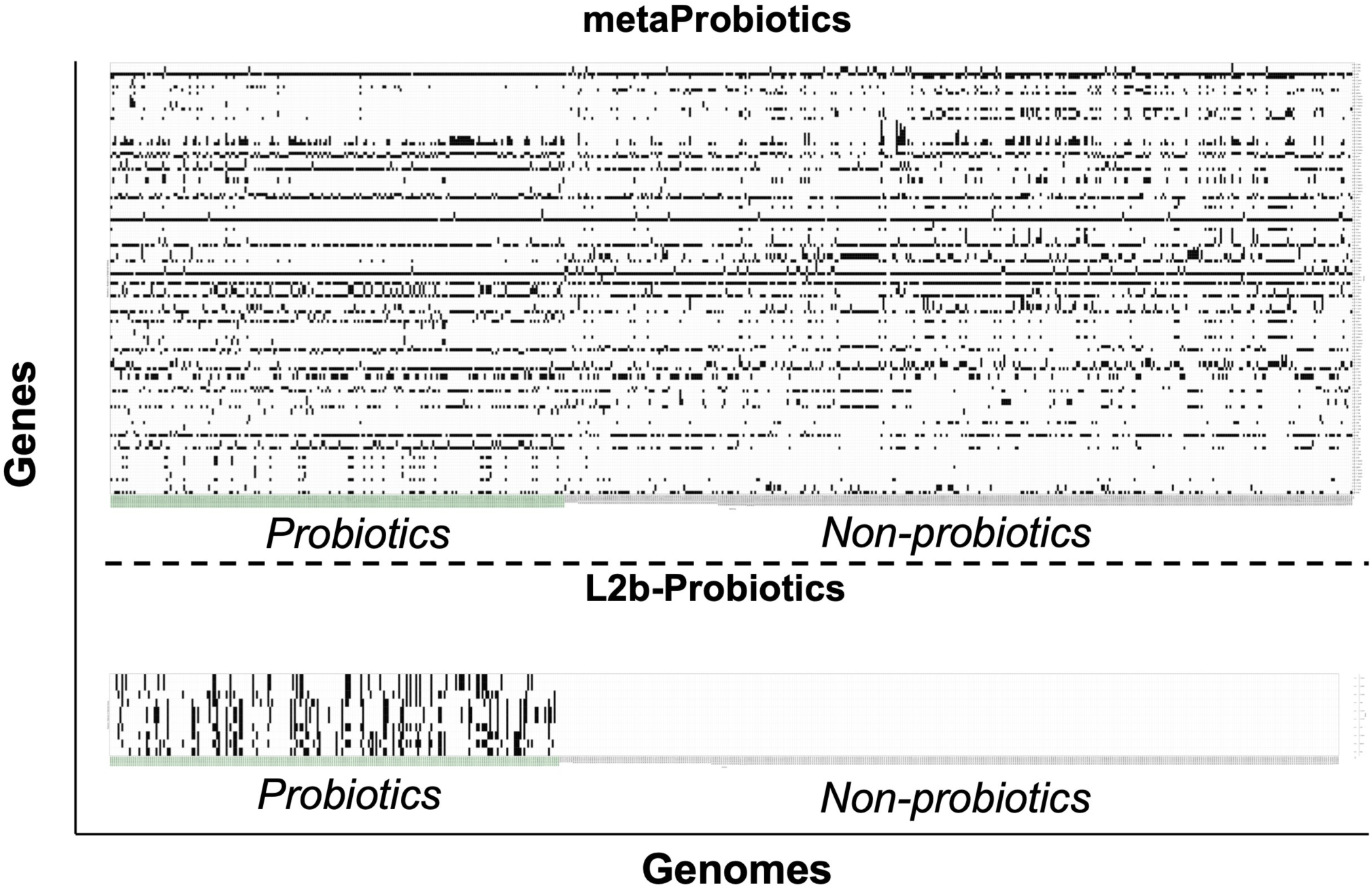
LOR-selected genes show clearer class-specific patterns than metaProbiotics-selected genes. Presence/absence heatmaps showing the top genes ranked by absolute log-odds ratio (LOR) in L2b-Probiotics (bottom) and representative genes reported by metaProbiotics (top). Rows are genes and columns are microbial genomes; probiotic and non-probiotic genomes separate more cleanly for the LOR-selected genes, indicating that the LOR strategy identifies more discriminative functional markers.

The visualization indicates clear distribution differences between the two classes. Several genes show strong enrichment in probiotic genomes, whereas others appear predominantly in non-probiotic genomes. These class-specific occurrence patterns suggest that the selected genes capture functional genomic signals associated with probiotic characteristics.

For comparison, we also generated a heatmap using representative genes reported by the metaProbiotics method. Comparing the upper and lower panels of Figure 2, the genes selected by the LOR-based strategy in L2b-Probiotics exhibit visually more distinct class-specific patterns between probiotic and non-probiotic genomes. This qualitative comparison suggests that the proposed gene feature construction strategy is effective in identifying biologically relevant markers for probiotic identification.

### Robustness to Genome Completeness

Genome assemblies derived from metagenomic sequencing are often incomplete. To evaluate the robustness of L2b-Probiotics under such conditions, we simulated different genome completeness levels by randomly subsampling genome sequences of non-overlapping fragments from across the genome, thereby simulating reduced sequencing depth and uneven coverage. Genome sequences were subsampled to retain 5%, 20%, 40%, 60%, and 80% of their original lengths. The trained model was then evaluated on these partially reconstructed genomes without further retraining.

As shown in Figure 3a, the classification accuracy remains relatively stable across different completeness levels. Although a slight performance degradation is observed at extremely low completeness, the model maintains reliable predictive performance even when only a small fraction of the genome is available.

**Figure 3.**
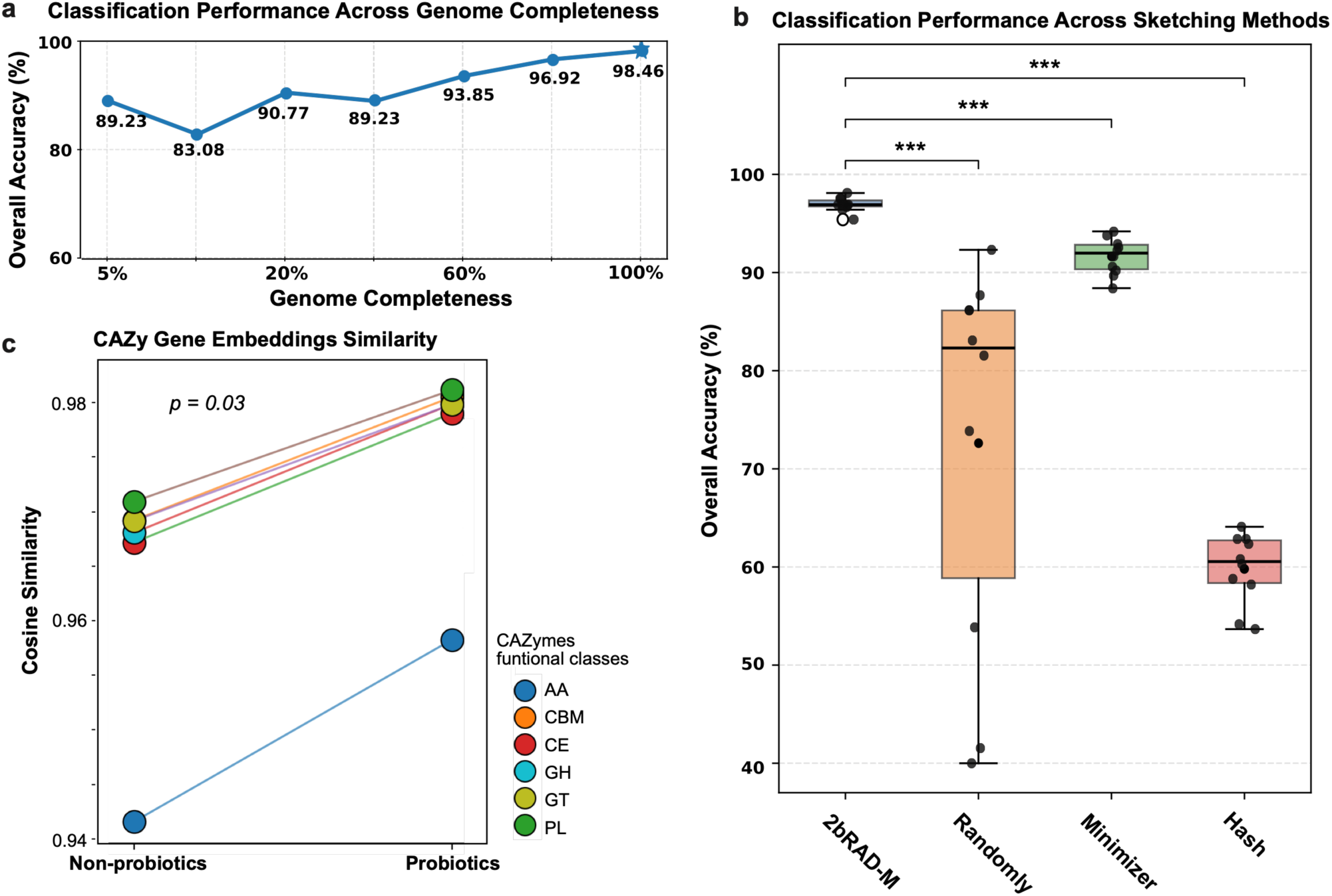
Robustness to genome incompleteness, sampling-strategy ablation, and biological validation of the genomic language model. (a) Classification accuracy across simulated genome-completeness levels (5%, 20%, 40%, 60%, and 80% of the original genome); accuracy remains stable, reaching 89.23% at 5% completeness. (b) Accuracy of the same deep-learning architecture under different genome-sketching strategies: 2bRAD-M versus random, minimizer, and hash-based sampling. P-values were computed with the Mann–Whitney U test. (c) Cosine similarity between CAZy gene embeddings and probiotic versus non-probiotic genome embeddings; higher similarity to probiotic genomes indicates that the embedding space captures functionally meaningful signals associated with probiotic activity.

These results demonstrate that L2b-Probiotics is robust to incomplete genomic data and is therefore suitable for applications involving metagenomic assemblies.

### Ablation Study

#### (a) Comparison of learning architectures

We evaluated different machine learning and deep learning architectures using the same input representation. The evaluated models include Random Forest, RNN, LSTM, and CNN architectures.

As shown in Table 2, classical machine learning and sequential models achieved relatively limited performance, with accuracies ranging from 34.0% to 85.0%. A CNN-based model without the gene-level branch achieved an accuracy of 96.0%, demonstrating the effectiveness of convolutional modeling for genomic fragment sequences.

**Table 2.** Ablation study: comparison of model architectures on the iProbiotics dataset. All models use 2bRAD-M-based input representations. L2b-Probiotics (full model) additionally incorporates the gene-level LOR branch.

| Model | Accuracy (%) |
|---|---|
| Random Forest | 34.0 |
| RNN | 62.0 |
| LSTM | 85.0 |
| CNN (sequence only) | 96.0 |
| L2b-Probiotics (full model) | **98.0** |

When the gene-level feature branch was incorporated, the full L2b-Probiotics model achieved the best performance with an accuracy of 98.0%. This improvement indicates that gene-level functional information provides complementary biological signals that enhance probiotic classification.

#### (b) Effectiveness of 2bRAD-M preprocessing

To evaluate whether the proposed 2bRAD-based preprocessing strategy preserves biologically informative signals for probiotic classification, we compared it with several alternative sampling approaches that generate inputs at the same sequence scale, including random sampling, minimizer-based sampling, and hash-based sampling. As shown in Figure 3b, the model using 2bRAD-M consistently achieves the highest classification performance among all sampling strategies.

Specifically, 2bRAD-M improves the overall accuracy by 24.3%, 4.6%, and 38.5% compared with random, minimizer, and hash sampling, respectively. Notably, although all methods compress the sequence representation to a comparable scale, the model trained on 2bRAD-M features maintains substantially higher predictive accuracy and exhibits a more stable distribution across repeated experiments. Statistical analysis using the Mann–Whitney U test further confirms that the performance differences between 2bRAD-M and the other sampling strategies are highly significant. These results suggest that the 2bRAD sampling strategy does not simply reduce the dimensionality of genomic inputs but also preserves more biologically meaningful sequence patterns relevant to microbial functional characteristics.

### Biological Validation of the Pretrained Language Model

To evaluate whether the pretrained genomic language model captures biologically meaningful sequence patterns, we conducted an additional analysis based on carbohydrate-active enzyme (CAZy) genes (Cantarel et al. 2009, Zheng J et al. 2023), which are known to play important roles in microbial metabolism and probiotic functionality. The detailed setting can be found in *Supplementary Materials*.

As shown in Figure 3c, the embeddings of CAZy genes exhibit significantly higher similarity with probiotic genomes than with non-probiotic genomes. These results provide biological evidence that the learned embedding space reflects meaningful functional relationships among genomic sequences, supporting the effectiveness of the language model used in L2b-Probiotics.

### External Validation on Metagenomic Datasets

To evaluate the generalization ability and practical utility of L2b-Probiotics beyond the iProbiotics benchmark, we conducted three external validation experiments on independent metagenomic datasets of increasing scale and clinical context. The results of all three experiments are summarized in Figure 4.

**Figure 4.**
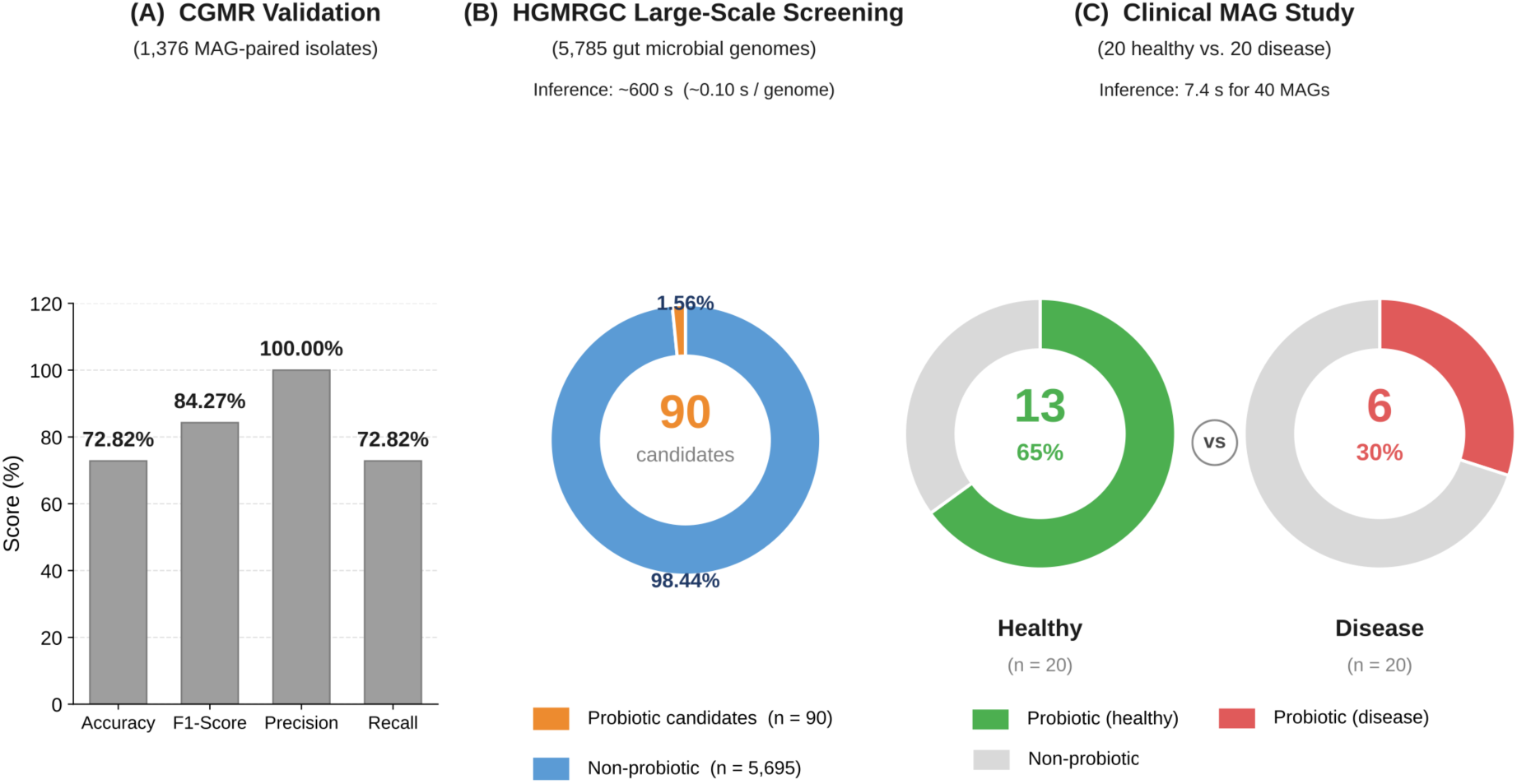
External evaluation of L2b-Probiotics on independent metagenomic datasets. (a) Screening of 1,376 CGMR isolates, with 72.82% predicted as probiotic candidates. The displayed accuracy, precision, recall, and F1 values should not be interpreted as performance against experimentally validated strain-level labels. (b) Large-scale screening of the HGMRGC database. (c) Proportion of MAGs classified as probiotic candidates in healthy versus disease-associated (coronary artery disease) gut microbiomes.

#### (a) Screening of the CGMR isolate collection

We applied L2b-Probiotics to 1,376 cultured isolates from the Chinese Gut Microbial Reference (CGMR) collection (Huang et al. 2024). The collection includes isolates from probiotic-associated taxa, but probiotic activity was experimentally examined for selected strains rather than established for every isolate.

L2b-Probiotics predicted 72.82% of the CGMR isolates as probiotic candidates (Figure 4a). We interpret this percentage as the positive prediction rate, rather than validated recall. The accompanying metric values in Figure 4a are consistent with treating every isolate as a positive reference, but such an assignment does not provide an independent test of probiotic function. This analysis therefore illustrates candidate screening in the CGMR collection; strain-level experimental validation remains necessary.

#### (b) Large-scale screening of the HGMRGC catalog

We applied L2b-Probiotics to all 5,785 species-level representative genomes in the Human Gut Microbiome Reference Genome Catalog (HGMRGC) (Wang *et al*. 2026), a comprehensive reference catalog constructed from 271,480 high-quality gut microbial genomes spanning diverse global populations. None of these genomes carry prior probiotic annotations, making this a purely prospective screening task. The results are presented as candidate predictions for future experimental verification.

The entire inference process was completed in approximately 600 seconds (0.10 seconds per genome), demonstrating the computational efficiency of the framework at database scale. L2b-Probiotics identified 90 genomes with predicted probiotic probability exceeding a threshold of p>0.5 as high-probiotic-potential candidates, representing 1.56% of the catalogued species (Figure 4b). This proportion should be regarded as a provisional estimate pending experimental verification. The identified candidates span multiple genera and may represent novel probiotic strains for downstream experimental validation. The 90 candidates, including genome accessions, taxonomic assignments, and predicted probiotic probabilities, will be listed in a supplementary table.

#### (c) Clinical application: healthy versus CAD patient MAGs

To investigate whether L2b-Probiotics can detect clinically meaningful differences in the proportion of probiotic-classified MAGs between health states, we assembled a small clinical cohort of 40 metagenome-assembled genomes drawn from the gut microbiomes of 20 healthy individuals and 20 patients with coronary artery disease (CAD). This experiment directly tests whether the model’s predictions are concordant with established biological expectations.

L2b-Probiotics completed inference on all 40 MAGs in 7.4 seconds on the same NVIDIA RTX 4090 GPU. The model predicted 13 out of 20 MAGs (65%) from healthy individuals as probiotic candidates, compared to only 6 out of 20 MAGs (30%) from disease patients (Figure 4c). This 2.2-fold higher proportion in the healthy group does not reach statistical significance at this sample size (Fisher’s exact test, two-sided P = 0.056) and should be regarded as exploratory; its direction is nevertheless concordant with clinical microbiome research reporting that probiotic-associated taxa, including *Lactobacillus*, *Bifidobacterium*, and related genera, are systematically depleted in patients with inflammatory bowel disease, metabolic disorders, and other gut-associated conditions (Fan and Pedersen 2021; Sanders et al. 2019).

Together, these three external analyses illustrate the application of L2b-Probiotics across cultured isolate collections, large-scale genome catalogs, and clinical metagenomes, while identifying candidates for subsequent experimental validation.

## Discussion

### Significance and Contributions

L2b-Probiotics advances computational probiotic identification by integrating sequence-level representations with biologically interpretable gene features. Previous methods primarily relied on either handcrafted k-mer frequencies, as in iProbiotics (Sun Y et al. 2022), or sequence embeddings, as in metaProbiotics (Wu et al. 2024), with the latter improving robustness to incomplete genomes. In contrast, L2b-Probiotics combines 2bRAD-M sketching and pretrained k-mer embeddings with a CNN-based sequence branch and a gene-level branch based on Prokka annotation (Seemann 2014) and LOR-based feature selection. This complementary design achieved 98.46% accuracy, compared with 91.98% for iProbiotics and 95.38% for metaProbiotics.

Beyond classification accuracy, the ablation experiments showed that 2bRAD-M sketching preserved informative sequence patterns more effectively than random, minimizer, and hash-based sampling. CAZy embedding analysis further supported the biological relevance of the learned representations, showing greater similarity between CAZy genes and probiotic genomes. Moreover, screening 5,785 gut microbial genomes from the HGMRGC database (Wang et al. 2026) demonstrated the framework’s scalability, while the higher proportion of predicted probiotic candidates in healthy than in disease-associated MAGs, although not statistically significant at the current cohort size (Fisher’s exact test, P = 0.056), points to a potential utility in microbiome studies that larger cohorts should test.

### Limitations and Future Directions

Several limitations warrant consideration. First, model evaluation primarily relied on repeated random splits of the iProbiotics dataset (648 genomes). Although LOR scores were calculated exclusively from training data to prevent information leakage, random partitions do not exclude closely related genomes from training and test sets. ANI-based filtering or taxonomically disjoint evaluation is needed to assess generalization beyond close genomic relatives. Paired comparisons across the repeated partitions, uncertainty estimates, and class-balanced metrics are also needed to establish the reliability of the observed accuracy differences. Second, the gene-level branch depends on Prokka annotation, which may become unreliable for highly fragmented genomes. Moreover, simulated genome subsampling does not fully reproduce the complexity of real metagenomic assemblies. Future work could explore annotation-independent gene representations, such as protein language model embeddings, to improve robustness to incomplete genomes. Third, probiotic status is a strain-level, clinically defined phenotype rather than an intrinsic genomic property (Hill et al. 2014); the model therefore learns genomic features of strains with reported probiotic evidence, and differences in taxonomic composition between the benchmark classes may contribute to its discriminative power. The candidates nominated here, including the 90 HGMRGC genomes, consequently require experimental validation before any probiotic claim can be made. Fourth, the pretraining corpus of 120 genomes is small by current standards, and the CAZy embedding analysis may be confounded by taxonomy, because probiotic taxa such as lactobacilli are naturally enriched in carbohydrate-active enzymes; larger and more diverse pretraining corpora and taxonomy-controlled analyses are needed to further validate the learned representations.

## Materials and Methods

### Overview of the Proposed Framework

The overall architecture of L2b**-Probiotics** is illustrated in Figure 5. Given a microbial genome represented as a nucleotide sequence *G* = (*b*_1_,…,*b*_L_) where *b*_i_ ∈ {*A*, *C*, *G*, *T*}, the goal of L2b-Probiotics is to determine whether the genome corresponds to a probiotic strain.

**Figure 5.**
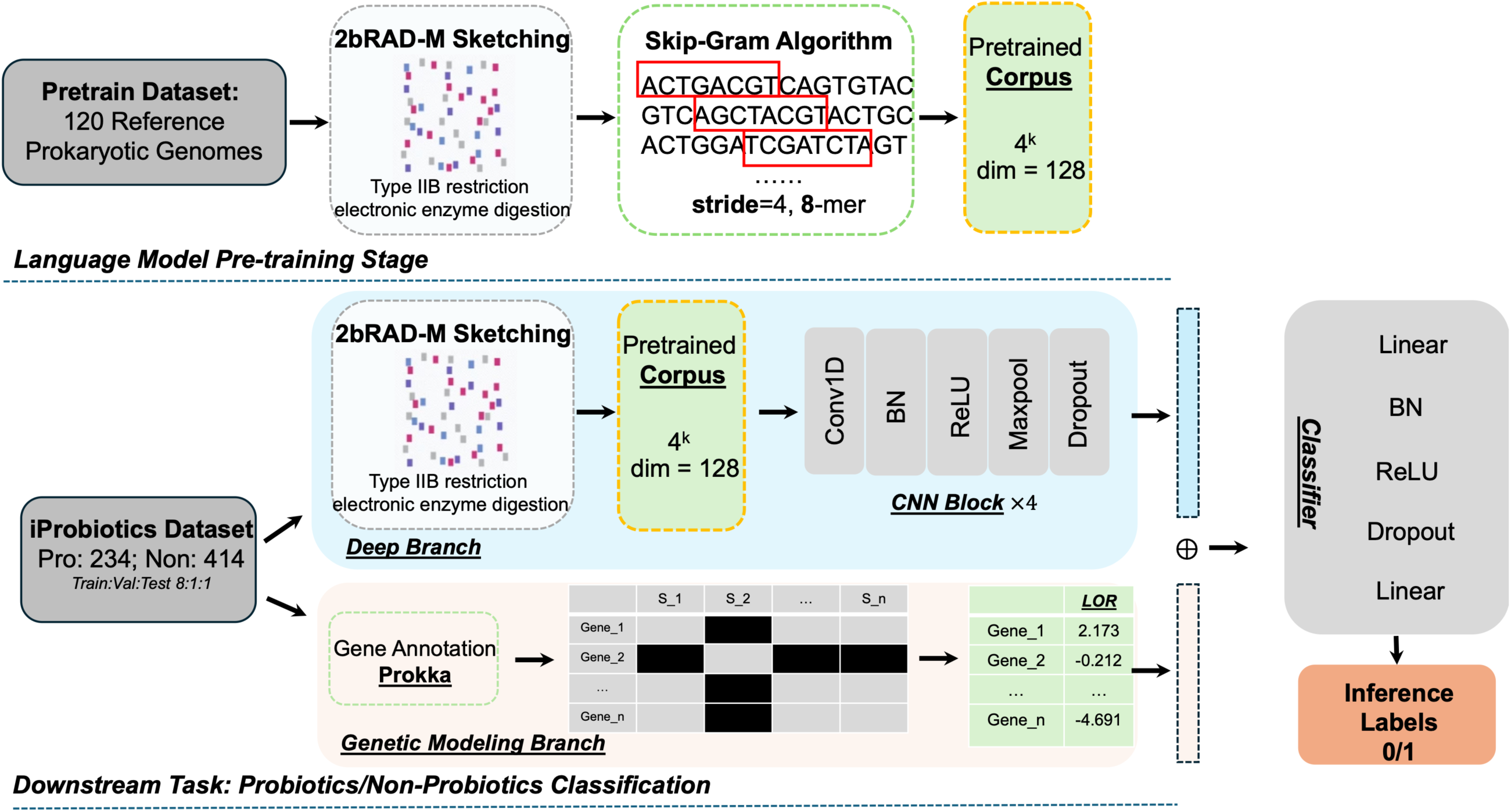
Overview of the L2b-Probiotics framework. The framework comprises two stages: pretraining of a genomic language model and downstream probiotic classification. During pretraining, reference prokaryotic genomes are segmented into overlapping 8-mers (k = 8) to build a genomic corpus, and a Skip-Gram model learns a 128-dimensional embedding vector for each of the 4^8^ = 65,536 possible 8-mers. In the downstream stage, a two-branch architecture is used: a deep sequence branch extracts sequence-level features from 2bRAD-M sketched genomes with a 1D convolutional neural network, while a gene-level branch derives functional features from genome annotation and log-odds-ratio (LOR) analysis. The two feature sets are fused and passed to a classification head that predicts the probiotic label.

### Genome Sketching using 2bRAD-M

To standardize genome representation while reducing sequence redundancy and improving computational efficiency, we adopt the 2bRAD-M genome sketching strategy as a preprocessing step.

The 2bRAD-M procedure simulates digestion by Type IIB restriction enzymes (e.g., BcgI in this study) and extracts fixed-length DNA fragments from the genome. The sketched genome can therefore be represented as a tag set *T* = {*t*_1_,…,*t*_n_}, where each tag *t*_i_ ∈ {*A*, *C*, *G*, *T*}^32^ is a 32 bp fragment. The 2b-genomes are expected to preserve biologically meaningful semantic information more effectively than random sampling methods.

In practice, a typical microbial genome (e.g., *GCA_000005845.2_K-12_substr_MG1655* and *GCA_000009045.1_168*) generates 2650 and 1668 tags, transforming the original genome sequence into a compact representation *T* ∈ {*A*, *C*, *G*, *T*}^n×32^. These tags serve as the input to the deep sequence branch of L2b-Probiotics.

### Pretraining of the Genomic Language Model

Pretraining genomic language models on reference genome collections can improve performance on downstream tasks. Therefore, we pretrained a Skip-Gram model on a corpus of 120 prokaryotic genomes and subsequently applied the learned representations to probiotic classification. The core assumption of Skip-Gram is that k-mers occurring in close proximity within genomic sequences tend to exhibit stronger contextual relationships. The pretraining procedure is illustrated in Figure 6a.

**Figure 6.**
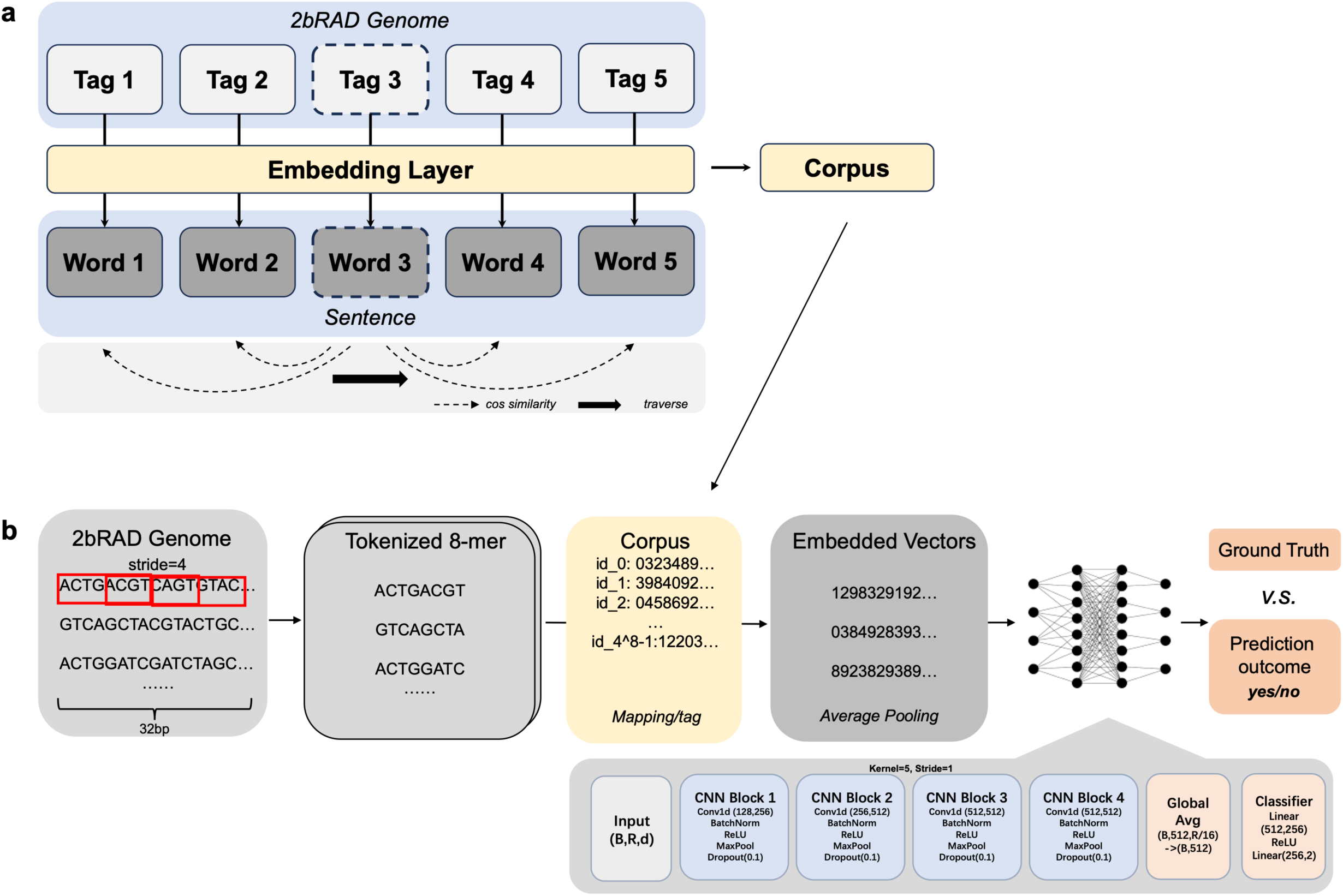
Pretraining and sequence-encoding components of L2b-Probiotics. (a) Pretraining of the genomic language model: genome sequences are segmented into overlapping k-mers to form a genomic corpus, and a Skip-Gram model learns an embedding vector for each k-mer; these embeddings are later used to encode genomic fragments. (b) Structure of the deep sequence branch: tag embeddings are processed by a 1D convolutional neural network composed of convolution, batch-normalization, ReLU activation, max-pooling, and dropout layers.

### Deep Sequence Feature and Gene-level Feature Extraction

To combine the representational capacity of deep features for capturing latent patterns in genomic data with biologically informed and interpretable features, we designed a dual-branch model architecture. For an input 2b-genome, the deep-learning branch (Figure 6b) first encodes the sample using the pretrained language model and then applies a CNN for feature extraction.

In parallel, to complement sequence-based representations, L2b-Probiotics incorporates gene-level functional information derived from genome annotation. Genome annotation is performed using Prokka (v.1.14.6) with its built-in reference set, including the bundled HAMAP HMMs and covariance models (CMs) to identify coding genes within genome *G*. Let 𝒢 = {*g*_1_,…,*g*_M_} denote the set of annotated genes.

To quantify the association between genes and probiotic functionality, we compute a log-odds ratio (LOR) score that measures the enrichment of a gene in probiotic genomes compared with non-probiotic genomes. The LOR score is defined as

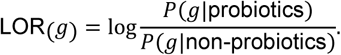

To incorporate gene importance into the representation, the gene counts are weighted by their corresponding LOR scores and normalized to obtain the final gene feature vector

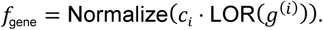

Genes with large positive LOR values are more frequently observed in probiotic genomes, while genes with negative values are more associated with non-probiotic genomes.

LOR scores were computed exclusively using the training split of the iProbiotics dataset. The resulting LOR scores were then applied as a fixed transformation to test samples. All genes are ranked according to the absolute value of their LOR scores, and the top *K* genes are selected to construct a gene feature space. For a given genome *G*, the occurrence frequency of these selected genes forms a gene count vector *c* = (*c*_1_,…,*c*_K_).

The sequence feature *f*_seq_ and gene feature *f*_gene_ are concatenated to obtain the final genome representation

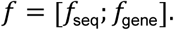

In this work, we developed L2b-Probiotics, a hybrid deep-learning framework that integrates 2bRAD-M genome sketching, pretrained genomic language representations, and interpretable gene-level features for probiotic identification. The model achieved 98.46% accuracy on the iProbiotics benchmark, while maintaining robustness to simulated genome incompleteness. Biological analyses supported the relevance of the learned representations, and applications to independent gut microbial genome datasets demonstrated the framework’s scalability and potential for probiotic candidate screening. Future work will focus on validation using independently labelled cohorts, improving robustness to fragmented assemblies, and integrating computational predictions with experimental characterization. Together, these findings establish L2b-Probiotics as a promising approach for scalable and biologically informed probiotic identification.

## Data Availability

The source code and pretrained models for L2b-Probiotics are available at https://github.com/HuangShiLab/L2b-Probiotics. The iProbiotics benchmark, the CGMR isolate set, and the HGMRGC genome catalogue analysed in this study were obtained from their respective original publications, which are cited in the main text. The 40 metagenome-assembled genomes used in the clinical analysis are available in the same repository. The list of 90 HGMRGC candidates will be included in the supplementary material.

## Author Contributions

**Caihao Sun:** Conceptualization, Methodology, Software, Formal analysis, Visualization, Writing – original draft. **Shuwen Hou:** Data curation, Investigation, Validation, Writing – review & editing. **Pan Huang:** Resources, Data curation, Writing – review & editing. **Jiachao Zhang:** Resources, Writing – review & editing. **Qixiao Zhai:** Supervision, Writing – review & editing. **Shi Huang:** Conceptualization, Supervision, Funding acquisition, Writing – review & editing.

